# Nonequilibrium dynamics of Pol II clusters unify condensate-mediated and diffusion-limited transcription

**DOI:** 10.64898/2026.12.02.770982

**Authors:** Minghao Li, Jialiang Wei, Jie Lin

## Abstract

RNA polymerase II (Pol II) appears in both large, stable condensates and small, transient clusters in cell nuclei, and it remains debated whether transcription is generally mediated by Pol II condensates or limited by random collisions between promoters and single Pol II molecules. Here we present a theory that unifies these two pictures by following Pol II through its kinetic states. Our theory predicts that a stable Pol II condensate and multiple small, transient Pol II clusters can coexist, with transcription of the corresponding genes being condensate-mediated or diffusion-limited, respectively. However, at most one stable Pol II condensate can exist within a euchromatic domain, and most gene transcription remains diffusion-limited. Furthermore, molecular dynamics simulations show that several promoters can share one condensate, and the number of simultaneously bound promoters is constrained by kinetic and steric upper bounds. Our theory reconciles condensate-mediated and diffusion-limited transcription and offers testable predictions for how cells switch between them.

## INTRODUCTION

Many experiments have reported localized clusters of transcriptional activity in the cell nucleus [1–8]. From mouse embryonic stem cells to zebrafish embryos, RNA polymerase II (Pol II) appears as a mixture of large, stable condensates and numerous small, transient clusters [9–13], suggesting that transcription of some genes is mediated by condensates [14–16]. The formation of stable Pol II condensates is consistent with the phase-separation affinity of Pol II’s carboxy-terminal domain [17, 18]. Meanwhile, the universality of Pol II condensates remains debated. In particular, stable Pol II condensates dissolve as stem cells differentiate [9, 12], and other experiments did not observe stable Pol II condensates [19, 20]. The absence of stable Pol II condensates in many cases suggests that condensate-mediated transcription may occur only in special cases (e.g., in stem cells); transcription in general still relies on random collisions between single diffusing Pol II molecules and promoters. Indeed, most mathematical models of gene expression in the systems-biology literature are based on the mass-action rule of chemical reactions, implicitly assuming that random collisions between diffusing Pol II and promoters limit transcription. These models have successfully explained numerous quantitative rules of transcription [21–26], e.g., the proportional scaling between mRNA level and cell volume [22, 27].

Thus, reconciling condensate-mediated and diffusion-limited transcription is critical to advancing our fundamental understanding of transcription. To address this challenge, we need to understand how multiple genes compete for a limited pool of free Pol II and the conditions under which Pol II condensates emerge. In this work, we present a nonequilibrium theory of transcription that explicitly considers Pol II transitions between different states, including freely diffusing and cluster-forming states. We began with a toy model of a single gene and showed how active transcription dictates condensate stability. Intriguingly, the model naturally yields two transcription modes: condensate-mediated and diffusion-limited. We generalized the model to multiple genes sharing the same free Pol II pool and revealed a “winner-take-all” phenomenon. Above a threshold Pol II concentration, a single stable Pol II condensate can coexist with multiple small and transient Pol II clusters. The gene associated with the stable condensate is transcribed at the maximum rate, while the other genes still exhibit diffusion-limited transcription. We simulated a stochastic version of the multiple-gene model and confirmed our theory’s predictions. Importantly, our model is consistent with the surprisingly sparse genome usage recently uncovered in Ref. [28]: individual cells typically transcribe only a small fraction of their genome at any given moment.

We next implemented molecular dynamics (MD) simulations and showed that our predictions hold in more complex situations involving Pol II diffusion and 3D chromatin structure. Critically, in this more realistic model, multiple genes can bind to the same Pol II condensate and maintain high transcription rates concurrently. Furthermore, our theory predicts kinetic and steric upper bounds for the number of genes a Pol II condensate can simultaneously harbor, verified by our MD simulations. In a nutshell, our theory reconciles the debate between condensate-mediated and diffusion-limited transcription; moreover, it shows that stable Pol II condensates and transient Pol II clusters can coexist in the same cell.

### Nonequilibrium theory of a Pol II cluster: the single-gene model

We started with a simple toy model with one gene to build intuition about the consequences of nonequilibrium Pol II dynamics. Inside a euchromatic domain with volume *V*, we partitioned Pol II into four subpopulations: (1) *N*_*f*_ copies in the diffusing state; (2) *N*_*c*_ copies inside the Pol II cluster; (3) *N*_*i*_ copies in the initiating state bound to the promoter; (4) *N*_*e*_ copies in the elongating state involved in transcription. If a free Pol II molecule encounters the Pol II cluster, it gets absorbed. If the promoter is empty, a Pol II molecule in the cluster is loaded onto the promoter at rate *k*_*load*_. Initiating Pol II bound to the promoter initiates transcription at a constant rate *k*_*ini*_. After transcription is complete, the elongating Pol II molecule leaves the gene and becomes free again (Fig. 1a). Pol II influx and efflux into and out of the cluster make the model intrinsically nonequilibrium. The time dependence of *N*_*c*_, *N*_*i*_, *N*_*e*_, and *N*_*f*_ follow as

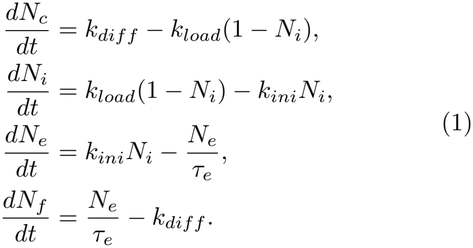

**FIG. 1.**
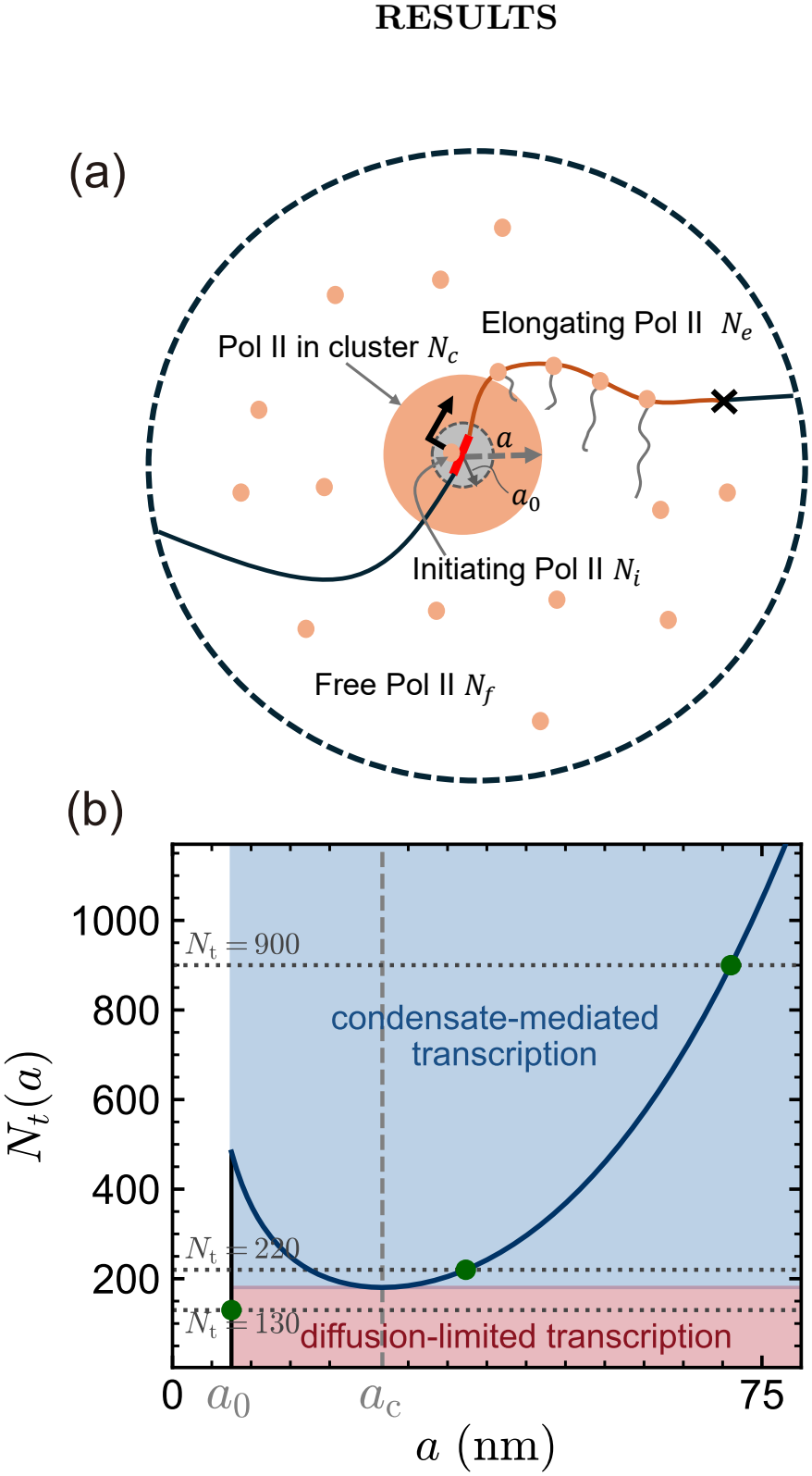
The single-gene model. (a) Pol II cycles among freely diffusing, cluster-associated, promoter-loaded (initiating), and elongating states within a euchromatic domain. *a* and *a*_0_ denote the sizes of the Pol II cluster and the bare promoter, respectively. The gene body is shown in orange and the flanking chromatin in black. (b) The total Pol II number required to sustain a condensate of radius *a* is given by Eq. (2). The minimum at *a*_*c*_ defines the threshold for a stable condensate to emerge. Horizontal dotted lines mark *N*_*t*_ = 130, 220, and 900; green markers show the bare-promoter state or the condensate state. Parameter values in this figure are in Supplemental Material, Table S2.

Here, *τ*_*e*_ is the time for a Pol II molecule to transcribe a gene. We modeled the cluster as a sphere of radius *a* and assumed diffusion is fast enough so that the spatial distribution of free Pol II is in quasi-equilibrium as the number of free Pol II changes. Therefore, the influx rate is *k*_*diff*_ = 4*πDaN*_*f*_ */V*, where *D* is the diffusion constant of free Pol II (Supplemental Material, Section A).

In the steady state, all variables are constant in time. If a stable Pol II cluster exists in the steady state (*N*_*c*_ *>* 0), the transcription rate, i.e., the copy number of mRNA molecules produced per unit time, reaches its maximum value, *k*_*tx,c*_ = *k*_*ini*_*k*_*load*_*/*(*k*_*ini*_ + *k*_*load*_). Meanwhile, if the total Pol II copy number is insufficient to sustain a steady state with a finite cluster, a stable cluster cannot form. In this work, we used “(stable) condensate” to mean a stable cluster with a finite *N*_*c*_. To see whether a stable condensate can form, we decomposed the total number of Pol II molecules in the steady state as

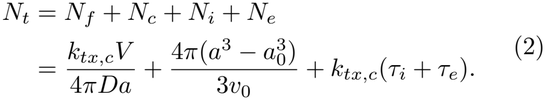

Here, *τ*_*i*_ ≡ 1*/k*_*ini*_ (i.e., the waiting time for an initiating Pol II molecule to start transcribing), *v*_0_ is the effective volume of a Pol II molecule within the cluster (accounting for other components), and *a*_0_ is the promoter radius, which we model as a sphere. Intriguingly, Eq. (2) is a non-monotonic function of *a*; therefore, for the stable condensate to occur, *N*_*t*_ must exceed the critical value *N*_*t,c*_ (Fig. 1b)—a phase transition.

For *N*_*t*_ *< N*_*t,c*_, no stable condensate forms, and transcription occurs only sporadically. In this case, transcription is diffusion-limited, and the transcription rate can be found via the influx of free Pol II to the bare promoter via *k*_*tx,d*_ = 4*πDa*_0_*N*_*f*_ */V*. In this case, most Pol II molecules are diffusing except that a few of them are sequestered in the cluster, initiating state, and elongating state, so that the transcription rate can be written as

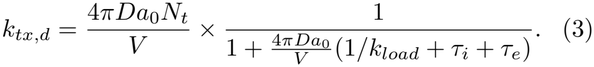

Here, the correction factor accounts for Pol II molecules awaiting loading (i.e., in the cluster) or initiating, or undergoing elongation (Supplemental Material, Section B1). For *N*_*t*_ *> N*_*t,c*_, the system allows a steady state with a finite *N*_*c*_ so that transcription is condensate-mediated (Fig. 1b). In the bistable regime where *N*_*t,c*_ *< N*_*t*_ *< N*_*t*_(*a*_0_), both transcription modes can occur in principle.

### Multiple-gene model and stochastic simulations

We extended the single-gene model to multiple genes sharing the same free Pol II pool, which is more biologically relevant. Each gene *i* has its own *N*_*c,i*_, *N*_*i,i*_ and *N*_*e,i*_, whereas *N*_*f*_ is common. Intriguingly, we uncovered a “winner-take-all “ phenomenon for the multiple-gene model. At most one stable condensate exists in the steady state (see the detailed proof in Supplemental Material, Section B3). This is because Pol II influx scales with the condensate radius, so the largest condensate absorbs free Pol II faster than smaller ones, eventually driving the smaller ones to dissolve. We remark that this kinetic ripening differs from Ostwald ripening in conventional liquid-liquid phase separation, which has a thermodynamic origin [29, 30].

In the multiple-gene model, Pol II retained by the other genes raises the critical number *N*_*t,c*_ required to sustain a condensate (Supplemental Material, Section B). Below it, transcription is diffusion-limited for all genes; above it, a stable condensate can coexist with small, transient clusters, producing a DLT/CMT-mixture (DCM) state. Therefore, in the multiple-gene model, either transcription of all genes is diffusion-limited (i.e., DLT-only), or it is a mixture of diffusion-limited and condensate-mediated transcription (DCM) (Fig. 2a, c and e). This coexistence resembles the large and small Pol II clusters observed in mouse embryonic stem cells and zebrafish embryos [9, 11, 12]. In the multiple-gene model, each separate euchromatic domain with its own free-Pol II pool can support at most one stable condensate, consistent with the spatial organization of Pol II and DNA observed experimentally [11].

**FIG. 2.**
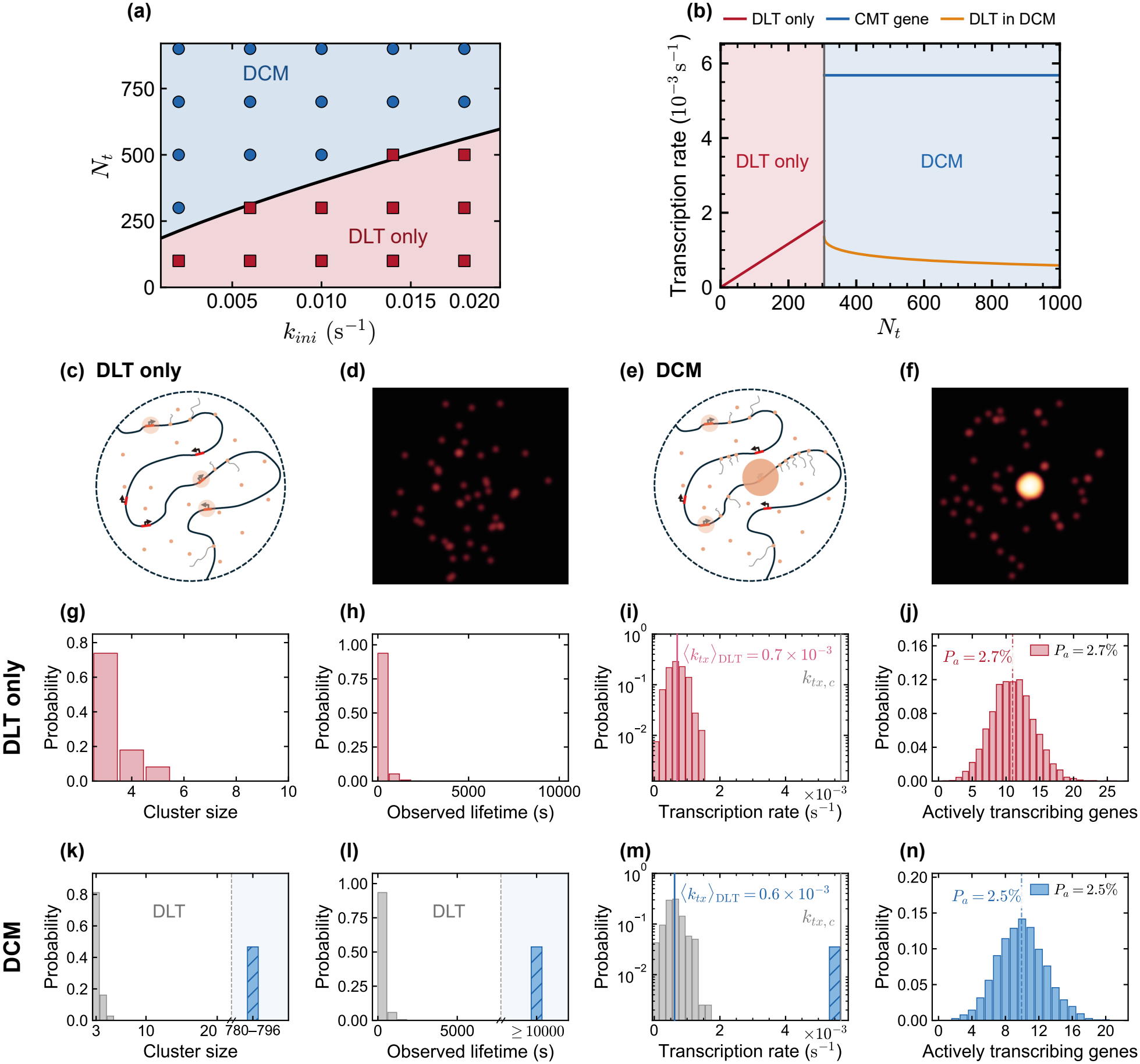
The multiple-gene model. (a) Phase diagram for a system of *n*_*g*_ = 400 genes as a function of the initiation rate *k*_*ini*_ and the Pol II copy number *N*_*t*_. Above the solid line, condensate-mediated and diffusion-limited transcription can simultaneously appear in the same cell. Simulations given different parameters exhibit the DLT-only state (red square) or DCM state (blue circle), in agreement with the theory (Supplemental Material, Section B). (b) The predicted transcription rate as a function of *N*_*t*_. The red curve gives the rate in the DLT-only state. In the DCM state, the CMT gene transcribes at *k*_*tx,c*_ (blue), while the remaining DLT genes transcribe at a lower rate (orange). (c–f) Schematics and simulated images of transient Pol II clusters in the DLT-only state (*N*_*t*_ = 130, c,d) and the DCM state along with a stable Pol II condensate (*N*_*t*_ = 900, e,f). (g-j) The steady-state distributions of cluster size, lifetime, transcription rates across all DLT genes, and the number of actively transcribing genes for the DLT-only state (*N*_*t*_ = 130). (k-n) The same analysis as (g-j) but for the DLT/CMT-mixture (DCM) state (*N*_*t*_ = 900). In the DCM state, a single stable condensate coexists with numerous small transient clusters. In (i) and (m), the gray line marks the condensate-mediated transcription rate *k*_*tx,c*_. The pink line in (i) and the blue line in (m) mark the mean transcription rate of DLT genes in each condition. In (k-m), hatched bars mark CMT observations. Parameter values for this figure are in Table S2.

To test our predictions, we simulated the multiple-gene model with *n*_*g*_ genes and treated the variables as random to include stochastic effects (Supplemental Material, Section D). We obtained the phase diagram of the system state as a function of *N*_*t*_ and the initiation rate *k*_*ini*_. The predicted phase boundary separating the DLT-only state and the DCM state, *N*_*t,c*_, agreed with simulations very well (Fig. 2a). For the parameters used in Fig. 2, the DLT-only state for *N*_*t*_ *> N*_*t,c*_ has a short lifetime compared with the simulation time; therefore, we neglect it here. Nevertheless, the DLT-only state can be stable for *N*_*t*_ *> N*_*t,c*_ for other parameters, which we leave for detailed discussion in the Supplemental Material, Section C5.

We also predict the transcription rates in the two phases (Fig. 2b). In the DLT-only phase, transcriptions of all genes are diffusion-limited, with the transcription rate of each gene given by 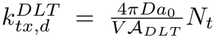, where 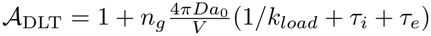 accounts for Pol II molecules awaiting loading or initiating, or undergoing elongation across all genes (Supplemental Material, Section B1). In the DCM phase, the CMT gene transcribes at the maximum rate *k*_*tx,c*_ and the transcription rate of each DLT gene is given by 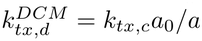, where *a* is the radius of the stable Pol II condensate. Intriguingly, the transcription rate splits into two distinct branches at the phase boundary, and DLT genes transcribe more slowly in the DCM phase than in the DLT-only phase because the condensate sequesters most Pol II molecules.

Our simulations nicely confirmed our predictions. In the DLT-only state, clusters are small and short-lived, and all genes transcribe at rates below *k*_*tx,c*_ (Fig. 2d, g–i). In the DCM state, one large condensate coexists with small transient clusters. The condensate-associated gene transcribes near *k*_*tx,c*_, and its lifetime exceeds the simulation time (Fig. 2f, k–m). We highlight that the DLT genes in the DCM state can have a lower mean transcription rate than the DLT genes in the DLT-only state, consistent with our theory (Fig. 2b, i and m). We also quantify global transcriptional activity by the time-averaged fraction of genes that are actively transcribed at a given moment, *P*_*a*_. Intriguingly, *P*_*a*_ can be quite low in our simulations for both the DLT-only and DCM states (Fig. 2j, n), consistent with the sparse genome usage revealed by single-cell full-length EU-labeled nascent RNA sequencing [28].

In our nonequilibrium theory, we associated each cluster with one gene by construction. To extend our theory beyond this assumption, we also studied a molecular-level model in which promoter-Pol II binding self-organizes without a predetermined relationship; therefore, multiple promoters can simultaneously bind to a single stable condensate, as shown below.

### Molecular-level model

We next used molecular dynamics (MD) simulations to extend our theory to a three-dimensional, molecular-level model. In this model, we explicitly modeled chromatin as a polymer, Pol II diffusion, and binding between Pol II molecules and gene promoters in 3D space (see model details in Supplemental Material, Section E). We first simulated the MD version of the single-gene model. We found that the mean populations of the four Pol II states closely match the single-gene theory with the same parameters, which supports the validity of the MD simulations (Fig. 3). We note that discrepancy may occur for Pol II copy numbers near the critical value *N*_*t,c*_ where a stable condensate can dissolve due to spatial effects not included in the theory (Supplemental Material, Section E2).

**FIG. 3.**
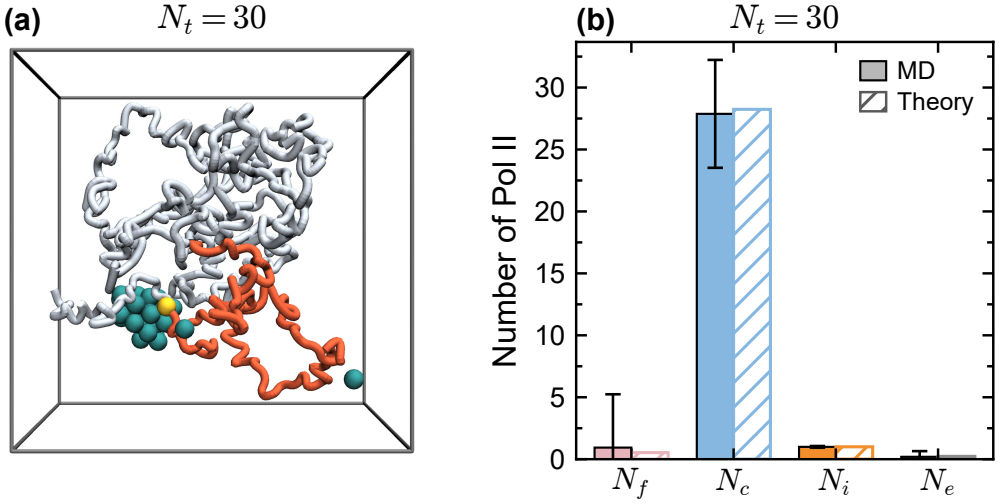
MD simulations of the single-gene model. (a) A snapshot in the CMT state (*N*_*t*_ = 30). Teal particles represent Pol II, the gray chain represents non-gene chromatin, the orange segment marks the gene body, and the yellow particle marks the promoter. (b) Corresponding mean populations at *N*_*t*_ = 30 (filled bars), compared with predictions from the single-gene theory using the same parameters in the MD simulations (hatched bars). Error bars show temporal standard deviations over the observation window. Numerical details are given in Supplemental Material, Section E.

We then simulated the MD version of the multiple-gene model with ten genes. At low total Pol II copy number, no stable condensate forms, and all genes exhibit DLT (Fig. 4a, b). At high total Pol II copy number, we observed a single large, stable condensate alongside small, transient clusters, consistent with our nonequilibrium theory (Fig. 4c, d). Furthermore, a key feature of the MD simulations is that multiple promoters can bind to the same stable condensate, and the corresponding genes transcribe near the maximal rate (Fig. 4e). We note that the transcription rates of DLT genes in the DCM case can be lower than those in the DLT-only case, even though the total Pol II copy number is higher. We highlight that promoter binding is self-organized and time-dependent, with promoters attaching to and detaching from condensates (Supplemental Material, Fig. S4). We note that a stable condensate cannot harbor too many promoters because high Pol II efflux, driven by simultaneous transcription of bound genes, would eliminate it. We estimate the kinetic upper bound (solid line in Fig. 4f) on the number of promoters that can simultaneously bind to the same condensate by treating the *n* promoters as an effective unit with loading rate *nk*_*load*_ and initiation rate *nk*_*ini*_ using the single-gene theory (Eq. (2)) and neglecting the correction due to the sequestration of Pol II molecules in DLT genes for simplicity. We compared this predicted upper bound with our MD simulations by tracking the number of promoters binding to the Pol II condensates, and found good agreement (Fig. 4f).

**FIG. 4.**
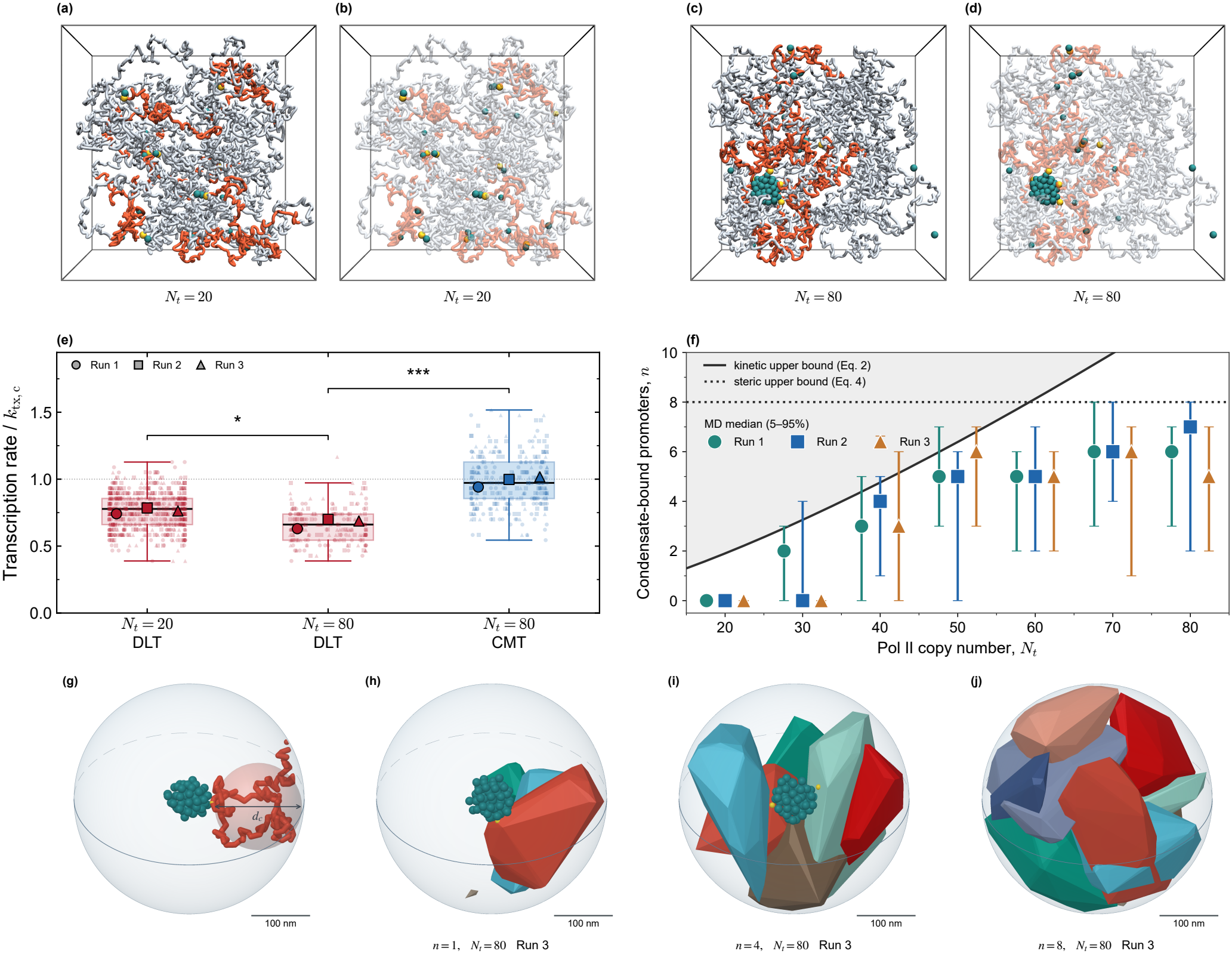
MD simulations of the multiple-gene model. (a–b) DLT-only state at *N*_*t*_ = 20: a snapshot; the same view with transparent chromatin. (c–d) Corresponding views of the DCM state at *N*_*t*_ = 80, where several promoters share a stable condensate. Colors are as in FIG. 3. (e) Transcription rates normalized by *k*_*tx,c*_ for DLT genes at *N*_*t*_ = 20 and DLT and CMT genes at *N*_*t*_ = 80. In the latter case, we use the time fraction *f* spent in contact with a Pol II condensate within a time window *t* = 2 *×* 10^4^*τ*_0_ to classify DLT and CMT genes: DLT for *f* ≤ 0.1 and CMT for *f* ≥ 0.9. Here, *τ*_0_ = *σ*^2^*/D*, where *σ* is the Pol II diameter and *D* is its free diffusion coefficient. Small symbols show observations from three independent simulations; large symbols show the corresponding run means. Boxes show medians and interquartile ranges; whiskers extend to the most distant observations within 1.5 interquartile ranges. Stars denote two-sided tests of the three run means (Welch’s test between DLT groups; paired *t* test within *N*_*t*_ = 80; * *p <* 0.05, * * * *p <* 0.001). (f) Number of promoters bound to the same condensate simultaneously versus *N*_*t*_. Symbols and vertical lines show the median and 5th–95th percentiles of each run over the full trajectory, with horizontal offsets for clarity. The solid line is the predicted upper bound. (g) Schematic of the chromatin steric hindrance effect, where *d*_*c*_ is the diameter of the space occupied by the chromatin chain carried by a condensate-bound promoter. (h-j) Chromatin organization around a condensate bound to (h) one, (i) four, or (j) eight promoters (*N*_*t*_ = 80, Run 3). Colored convex hulls represent chromatin segments assigned to different promoters, based on beads within 200 nm of the condensate center (see details in Supplemental Material, Section E3).

We note that for large *N*_*t*_ (e.g., *N*_*t*_ = 60 − 80), the number of condensate-bound promoters *n* is below the predicted kinetic upper bound. We propose that this is due to steric hindrance: chromatin carried by a condensate-bound promoter restricts the binding of other promoters. To find this steric upper bound, we assume that the chromatin carried by a promoter occupies a spherical space with diameter *d*_*c*_ (Fig. 4 g). When the space around the condensate is fully packed by chromatin, we estimate the upper bound as

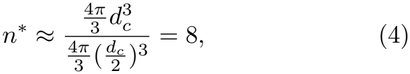

where we assume the condensate radius *a* ≪ *d*_*c*_. The predicted steric upper bound is consistent with our simulations (dotted line in Fig. 4f). We also confirmed steric hindrance effects by directly observing the chromatin structures. Indeed, when *n* = 8, the chromatin is fully packed around the condensate, which can no longer harbor additional promoters (Fig. 4h-j).

## DISCUSSION

In this work, we reconcile the debate between condensate-mediated and diffusion-limited transcription by proposing a nonequilibrium model with Pol II clusters. Our model predicts the coexistence of a stable Pol II condensate and multiple small transient Pol II clusters at high Pol II copy number and only transient Pol II clusters at low Pol II copy number. The same transition can also happen by tuning other parameters, such as the initiation rate. Our theory suggests a concrete interpretation of cell-type differences—for example, the disappearance of large Pol II condensates as embryonic stem cells differentiate could reflect a drop in the Pol II level, a prediction that can be tested, e.g., by perturbing Pol II levels with inducible degradation while imaging condensates and transcription in the same cells. Conversely, one can also test whether stable Pol II condensates can emerge after inducing Pol II expression.

An important prediction of our multiple-gene theory is the winner-take-all phenomenon: only a single stable Pol II condensate can exist within the same euchromatic domain, consistent with observations in zebrafish embryos [11]. Our prediction is also consistent with experiments in mouse embryonic stem cells, where only a few stable Pol II condensates were observed [9]. We highlight that the winner-take-all phenomenon in this work is driven by nonequilibrium Pol II flux, distinct from Ostwald ripening of conventional liquid-liquid phase separation [29, 30].

In the molecular-level model, a stable Pol II condensate is not tied to one gene: promoters dynamically attach to and detach from it. Genes bound to the same condensate can maintain high transcription rates concurrently. This shared high-activity state suggests that condensates could coordinate expression levels. Our theory also predicts a kinetic upper bound due to transcription activity and a steric upper bound due to steric hindrance on the number of genes that can share a condensate simultaneously.

Several limitations of our model point to directions for future work. We treated the condensate as a structureless cluster maintained solely by Pol II capture. However, mediators, transcription factors, and RNA also contribute to condensate formation and may couple condensate stability to elongation. We also neglected sequence specificity and three-dimensional chromatin organization beyond a coarse-grained polymer. Promoter mobility, which allows promoters to encounter and share condensates in our MD simulations, may also be constrained by loop extrusion [31].

## Acknowledgments

The research was funded by the National Key Research and Development Program of China (2024YFA0919600), the National Natural Science Foundation of China (Grant No. 12474190) and Peking-Tsinghua Center for Life Sciences grants.

## References

[1] Derick G. Wansink, Wouter Schul, Ineke van der Kraan, Bas van Steensel, Roel van Driel, and Luitzen de Jong. Fluorescent labeling of nascent RNA reveals transcription by RNA polymerase II in domains scattered throughout the nucleus. Journal of Cell Biology, 122(2):283–293, 1993.

[2] D. A. Jackson, A. B. Hassan, R. J. Errington, and P. R. Cook. Visualization of focal sites of transcription within human nuclei. The EMBO Journal, 12(3):1059–1065, 1993.

[3] F. J. Iborra, A. Pombo, D. A. Jackson, and P. R. Cook. Active RNA polymerases are localized within discrete transcription ‘factories’ in human nuclei. Journal of Cell Science, 109(6):1427–1436, 1996.

[4] Dean A. Jackson, Francisco J. Iborra, Erik M. M. Manders, and Peter R. Cook. Numbers and organization of RNA polymerases, nascent transcripts, and transcription units in HeLa nuclei. Molecular Biology of the Cell, 9(6):1523–1536, 1998.

[5] Carmelo Ferrai, Sheila Q. Xie, Paolo Luraghi, Davide Munari, Francisco Ramirez, Miguel R. Branco, Ana Pombo, and Massimo P. Crippa. Poised transcription factories prime silent uPA gene prior to activation. PLoS Biology, 8(1):e1000270, 2010.

[6] Ibrahim I. Cissé, Ignacio Izeddin, Sebastien Z. Causse, Lydia Boudarene, Adrien Senecal, Leila Muresan, Claire Dugast-Darzacq, Bassam Hajj, Maxime Dahan, and Xavier Darzacq. Real-time dynamics of rna polymerase ii clustering in live human cells. Science, 341(6146):664–667, 2013.

[7] Mian Wei, Xiaoying Fan, Miao Ding, Ruifeng Li, Shipeng Shao, Yingping Hou, Shaoshuai Meng, Fuchou Tang, Cheng Li, and Yujie Sun. Nuclear actin regulates inducible transcription by enhancing RNA polymerase II clustering. Science Advances, 6(16):eaay6515, 2020.

[8] Linda S. Forero-Quintero, William Raymond, Tetsuya Handa, Matthew N. Saxton, Tatsuya Morisaki, Hiroshi Kimura, Edouard Bertrand, Brian Munsky, and Timothy J. Stasevich. Live-cell imaging reveals the spatiotemporal organization of endogenous RNA polymerase II phosphorylation at a single gene. Nature Communications, 12(1):3158, 2021.

[9] Won-Ki Cho, Jan-Hendrik Spille, Micca Hecht, Choongman Lee, Charles Li, Valentin Grube, and Ibrahim I. Cisse. Mediator and rna polymerase ii clusters associate in transcription-dependent condensates. Science, 361(6400):412–415, 2018.

[10] Agnieszka Pancholi, Tim Klingberg, Weichun Zhang, Roshan Prizak, Irina Mamontova, Amra Noa, Marcel Sobucki, Andrei Yu Kobitski, Gerd Ulrich Nienhaus, Vasily Zaburdaev, and Lennart Hilbert. RNA polymerase II clusters form in line with surface condensation on regulatory chromatin. Molecular Systems Biology, 17(9):e10272, 2021.

[11] Mark E. Pownall, Liyun Miao, Charles E. Vejnar, Ons M’Saad, Alice Sherrard, Megan A. Frederick, Maria D. J. Benitez, Curtis W. Boswell, Kenneth S. Zaret, Joerg Bewersdorf, and Antonio J. Giraldez. Chromatin expansion microscopy reveals nanoscale organization of transcription and chromatin. Science, 381(6653):92–100, 2023.

[12] Tim Klingberg, Irina Wachter, Agnieszka Pancholi, Matthias Akyel, Yomna Gohar, Priya Kumar, Ana Miguel Fernandes, Yuzhi Bao, Alica Schmidt-Heydt, Marcel Piepers, Alicia Günthel, Marcel Sobucki, Elisa Kämmer, Süheyla Eroğlu-Kayıkçı, Stephan Allgeier, Sylvia Erhardt, Vasily Zaburdaev, Carmelo Ferrai, and Lennart Hilbert. Stem cell differentiation disperses transcriptional clusters via a conserved surface-condensate trajectory. Advanced Science, 13(49):e75924, 2026.

[13] Apratim Mukherjee, Manya Kapoor, Kareena Shankta, Samantha Fallacaro, Raymond D. Carter, Gabriela Hayward-Lara, Puttachai Ratchasanmuang, Yara I. Haloush, and Mustafa Mir. A single cluster of RNA polymerase II molecules is stably associated with active genes. Nature Communications, 17(1):2580, 2026.

[14] Denes Hnisz, Krishna Shrinivas, Richard A Young, Arup K Chakraborty, and Phillip A Sharp. A phase separation model for transcriptional control. Cell, 169(1):13–23, 2017.

[15] Jonathan E Henninger, Ozgur Oksuz, Krishna Shrinivas, Ido Sagi, Gary LeRoy, Ming M Zheng, J Owen Andrews, Alicia V Zamudio, Charalampos Lazaris, Nancy M Hannett, et al. Rna-mediated feedback control of transcriptional condensates. Cell, 184(1):207–225, 2021.

[16] Karsten Rippe and Argyris Papantonis. Rna polymerase ii transcription compartments—from factories to condensates. Nature Reviews Genetics, 26(11):775–788, 2025.

[17] Huasong Lu, Dan Yu, Anders S. Hansen, Sourav Ganguly, Rongdiao Liu, Alec Heckert, Xavier Darzacq, and Qiang Zhou. Phase-separation mechanism for C-terminal hyperphosphorylation of RNA polymerase II. Nature, 558(7709):318–323, 2018.

[18] Marc Boehning, Claire Dugast-Darzacq, Marija Rankovic, Anne S. Hansen, Tack Yu, Hervé Marie-Nelly, David T. McSwiggen, Goran Kokić, George M. Dailey, Patrick Cramer, Xavier Darzacq, and Markus Zweckstetter. Rna polymerase ii clustering through carboxy-terminal domain phase separation. Nature Structural & Molecular Biology, 25(9):833–840, 2018.

[19] Ziqing W. Zhao, Rahul Roy, J. Christof M. Gebhardt, David M. Suter, Alec R. Chapman, and X. Sunney Xie. Spatial organization of RNA polymerase II inside a mammalian cell nucleus revealed by reflected light-sheet superresolution microscopy. Proceedings of the National Academy of Sciences, 111(2):681–686, 2014.

[20] Susanne Leidescher, Johannes Ribisel, Simon Ullrich, Yana Feodorova, Erica Hildebrand, Alexandra Galitsyna, Sebastian Bultmann, Stephanie Link, Katharina Thanisch, Christopher Mulholland, Job Dekker, Heinrich Leonhardt, Leonid Mirny, and Irina Solovei. Spatial organization of transcribed eukaryotic genes. Nature Cell Biology, 24(3):327–339, February 2022.

[21] Johan Paulsson. Summing up the noise in gene networks. Nature, 427(6973):415–418, 2004.

[22] Jie Lin and Ariel Amir. Homeostasis of protein and mrna concentrations in growing cells. Nature Communications, 9(1):4496, 2018.

[23] Qirun Wang and Jie Lin. Heterogeneous recruitment abilities to RNA polymerases generate nonlinear scaling of gene expression with cell volume. Nature Communications, 12(1):6852, November 2021.

[24] Qirun Wang and Jie Lin. Homeostasis of mRNA concentrations through coupling transcription, export, and degradation. iScience, 27(8):110531, August 2024.

[25] Yichen Yan and Jie Lin. Fitness-driven scaling laws between mrna and protein levels. Phys. Rev. Lett., 137:048402, Jul 2026.

[26] Xin Gao, Michael Lanz, Rosslyn Grosely, Jonas Cremer, Joseph Puglisi, and Jan M. Skotheim. The proportional scaling of mrna and ribosome concentrations controls eukaryotic cell growth. Nature Cell Biology, 28:1901–1912, August 2026. Published online 25 August 2026.

[27] Matthew P. Swaffer, Georgi K. Marinov, Huan Zheng, Lucas Fuentes Valenzuela, Crystal Yee Tsui, Andrew W. Jones, Jessica Greenwood, Anshul Kundaje, William J. Greenleaf, Rodrigo Reyes-Lamothe, and Jan M. Skotheim. RNA polymerase II dynamics and mRNA stability feedback scale mRNA amounts with cell size. Cell, 186(24):5254–5268, 2023.

[28] Shaoqian Ma, Yantao Hong, Junhan Chen, Jingzhao Xu, and Xiaohua Shen. Single-cell nascent transcription reveals sparse genome usage and plasticity. Cell, 188(24):6873–6891.e23, 2025.

[29] Masao Doi. Soft matter physics. Oxford University Press, 2013.

[30] Joel Berry, Clifford P Brangwynne, and Mikko Haataja. Physical principles of intracellular organization via active and passive phase transitions. Reports on Progress in Physics, 81(4):046601, 2018.

[31] Iain F Davidson and Jan-Michael Peters. Genome folding through loop extrusion by smc complexes. Nature reviews Molecular cell biology, 22(7):445–464, 2021.

