## Supplemental Material for "Nonequilibrium dynamics of Pol II clusters unify condensate-mediated and diffusion-limited transcription"


(Dated: December 3, 2026)

#### CONTENTS



| | | | |
|---|---|---|---|
| Section A | Diffusion-limited influx of the transcriptional cluster | | 2 |
| Section B | Multiple-gene steady states and the winner-take-all instability | | 2 |
| | B1 | Steady-state partition and the free-pool amplification factor | 2 |
| | B2 | Phase boundary of the condensate-mediated state | 3 |
| | B3 | Winner-take-all: two large condensates cannot stably coexist | 3 |
| Section C | Stochastic description: master equation, Fokker–Planck equation, and effective potential | | 4 |
| | C1 | Master equation | 4 |
| | C2 | Fokker–Planck approximation | 4 |
| | C3 | Stationary distribution and the effective potential | 5 |
| | C4 | Radius representation | 5 |
| | C5 | Nucleation time from the DLT-only state and lifetime of a Pol II condensate | 5 |
| Section D | Stochastic simulations of the multi-gene model | | 7 |
| Section E | Molecular dynamics simulations | | 8 |
| | E1 | Details of MD simulations | 8 |
| | E2 | Single-gene analysis | 9 |
| | E3 | Multiple-gene analysis | 9 |
| | References | | 10 |

### Section A. DIFFUSION-LIMITED INFLUX OF THE TRANSCRIPTIONAL CLUSTER

We derive the influx rate $k_{diff}$ of free Pol II molecules onto a spherical cluster of radius $a$, used in Eq. (1) of the main text. This is the classic Smoluchowski problem. We assume that diffusion is fast enough that the free Pol II concentration $n(r)$ around the cluster relaxes to a quasi-steady state and obeys the spherically symmetric Laplace equation

$$\frac{1}{r^2}\frac{d}{dr}\left(r^2\frac{dn}{dr}\right) = 0 \qquad \Longrightarrow \qquad n(r) = C_1 + \frac{C_2}{r}. \tag{S1}$$

We impose perfect absorption at the cluster surface and a uniform concentration far away,

$$n(a) = 0, \qquad n(\infty) = \frac{N_f}{V}, \tag{S2}$$

where $V$ is the volume of the euchromatic domain. We can approximate $n(\infty) = N_f/V$ because the size of the system is much larger than the condensate size. The solution and the total influx onto the cluster follow:

$$n(r) = n(\infty)\left(1 - \frac{a}{r}\right), \qquad k_{diff} = 4\pi a^2 D \left.\frac{\mathrm{d}n}{\mathrm{d}r}\right|_{r=a} = \frac{4\pi D a}{V} N_f \tag{S3}$$

Eq. (S3) applies equally to the bare promoter: setting $a = a_0$ gives the diffusion-limited initiation flux of the main text, $k_{tx,d} = \frac{4\pi D a_0}{V} N_f$.

### Section B. MULTIPLE-GENE STEADY STATES AND THE WINNER-TAKE-ALL INSTABILITY

#### B1. Steady-state partition and the free-pool amplification factor

Consider $n_g$ genes sharing the same pool of free Pol II. In the steady state, each gene $i$ has its own cluster number $N_{c,i}$, initiation number $N_{i,i}$, and elongation number $N_{e,i}$, while $N_f$ is common. As we prove later, in the steady state, there is only one gene that is surrounded by a condensate, which we denote as the condensate-mediated-transcription (CMT) gene. In the following, we first consider the DLT/CMT-mixture state. As in the single-gene case, the CMT gene transcribes at the maximum rate

$$k_{tx,c} = \frac{k_{ini} k_{load}}{k_{ini} + k_{load}}, \tag{S4}$$

with its initiating number, elongating number to be

$$N_{i,c} = \frac{k_{tx,c}}{k_{ini}}, \qquad N_{e,c} = k_{tx,c}\tau_e, \tag{S5}$$

and its cluster contains $N_{c,c} = 4\pi(a^3 - a_0^3)/(3v_0)$ Pol II molecules, with the promoter itself contributing the excluded volume $4\pi a_0^3/(3v_0)$.

A diffusion-limited-transcription (DLT) gene (bare promoter) is transcribed sporadically at the diffusion-limited flux,

$$k_{tx,d} = \frac{4\pi D a_0}{V} N_f. \tag{S6}$$

In the steady state, flux balance requires that

$$k_{tx,d} = k_{load} N_{c,d} = k_{ini} N_{i,d} = \frac{N_{e,d}}{\tau_e}. \tag{S7}$$

We note that $N_{c,d}$, $N_{i,d}$, and $N_{e,d}$ are time-averaged variables here. In the stochastic simulations, their instantaneous values are random. We note that for DLT genes, $N_{c,d} < 1$, so $k_{load} N_{c,d}$ is essentially the effective loading rate.

Summing the number of Pol II molecules over all genes,

$$N_t = N_f + N_{c,c} + N_{i,c} + N_{e,c} + (n_g - 1)\left(N_{c,d} + N_{i,d} + N_{e,d}\right). \tag{S8}$$

We can rewrite the conservation equation as

$$N_t = \mathcal{A}N_f + \frac{4\pi(a^3 - a_0^3)}{3v_0} + k_{tx,c}\left(\frac{1}{k_{ini}} + \tau_e\right), \tag{S9}$$

with the amplification factor

$$\mathcal{A} = 1 + (n_g - 1)\frac{4\pi D a_0}{V}\left(\frac{1}{k_{load}} + \frac{1}{k_{ini}} + \tau_e\right). \tag{S10}$$

The $\mathcal{A}N_f$ term in Eq. (S9) denotes the number of Pol II molecules that are either free or sequestered at DLT genes.

It is straightforward to generalize the above derivation to the DLT-only case where

$$N_t = N_f + n_g\big(N_{c,d} + N_{i,d} + N_{e,d}\big). \tag{S11}$$

Using Eq. (S7), we find that

$$N_t = \mathcal{A}_{\mathcal{DLT}} N_f, \tag{S12}$$

$$\mathcal{A}_{\mathcal{DLT}} = 1 + n_g\frac{4\pi D a_0}{V}\left(\frac{1}{k_{load}} + \frac{1}{k_{ini}} + \tau_e\right). \tag{S13}$$

Setting $n_g = 1$, we return to the single-gene theory.

##### B2. Phase boundary of the condensate-mediated state

Using the steady-state influx balance of the CMT gene, $(4\pi Da/V)N_f = k_{tx,c}$, we can rewrite Eq. (S9) as

$$N_t(a) = \mathcal{A}\,\frac{k_{tx,c}V}{4\pi D a} + \frac{4\pi(a^3 - a_0^3)}{3v_0} + k_{tx,c}\left(\frac{1}{k_{ini}} + \tau_e\right), \tag{S14}$$

which gives the total Pol II number required to sustain a condensate of radius $a$. The first term decreases with $a$ while the second increases, so $N_t(a)$ is non-monotonic. Its minimum defines the critical number of total Pol II molecules that can generate a stable Pol II condensate where

$$a_{\min} = \left(\frac{\mathcal{A}\,k_{tx,c}\,v_0 V}{16\pi^2 D}\right)^{1/4}, \qquad N_{t,c} = N_t(a_{\min}), \tag{S15}$$

This is the solid-phase boundary in Fig. 2a of the main text. For $N_t < N_{t,c}$, no stable condensate exists (DLT-only). For $N_t > N_{t,c}$, a condensate steady state exists, and for $N_{t,c} < N_t < N_t(a_0)$ it coexists with the DLT-only steady state (bistability), and we leave the detailed discussion of the transition between the two states in Sections C.

##### B3. Winner-take-all: two large condensates cannot stably coexist

We now show that, in the DLT/CMT-mixture (DCM) state, at most one stable condensate can exist. Suppose two genes $i = 1, 2$ have condensates of radius $a_i$, respectively. Both clusters capture free Pol II from the same free pool $N_f$, and in the steady state each cluster must capture free Pol II exactly as fast as its own promoter releases them,

$$\frac{4\pi D a_1}{V}N_f = k_{tx,c}, \qquad \frac{4\pi D a_2}{V}N_f = k_{tx,c} \quad \Longrightarrow \quad a_1 = a_2 \equiv a^*, \tag{S16}$$

The two balance equations can hold simultaneously only if $a_1 = a_2$. The cluster dynamics of Eq. (1) of the main text applies to each gene separately. Writing $n_i \equiv N_{c,i}$ for cluster $i$,

$$\dot{n}_i = \frac{4\pi D a_i}{V}\,N_f - k_{tx,c}, \tag{S17}$$

where $N_f$ adjusts instantaneously according to the conservation law, $N_f = \left(N_t - N_e^{\text{tot}} - N_i^{\text{tot}} - \sum_j n_j\right)$. $N_i^{\text{tot}}$ and $N_e^{\text{tot}}$ are the total numbers of initiating and elongating Pol II in the domain, respectively. We consider such a perturbation from the symmetric state $n_1 = n_2 = n^* = 4\pi(a^{*3} - a_0^3)/(3v_0)$: moving one Pol II from cluster 2 to cluster 1, $\delta n_1 = -\delta n_2$. The total cluster content is unchanged, so to linear order the free pool does not respond, $\delta N_f = 0$. Linearizing Eq. (S17) gives

$$\frac{\mathrm{d}\,\delta n_1}{\mathrm{d}t} = N_f^* \left.\frac{d}{dn}\left[\frac{4\pi D a(n)}{V}\right]\right|_{n^*} \delta n_1 = N_f^* \frac{D v_0}{V a^{*2}}\,\delta n_1, \tag{S18}$$

where we use $da/dn = v_0/(4\pi a^2)$. The growth rate

$$\gamma = N_f^* \frac{D v_0}{V a^{*2}} > 0 \tag{S19}$$

is strictly positive, so the small imbalance grows exponentially. Eventually, only one stable condensate can survive.

#### Section C. STOCHASTIC DESCRIPTION: MASTER EQUATION, FOKKER–PLANCK EQUATION, AND EFFECTIVE POTENTIAL

In this section, we derive an effective potential for the size of a Pol II cluster and use it to show how the stability of the DLT and CMT states depends on the total Pol II copy number $N_t$.

##### C1. Master equation

Consider a single candidate cluster of size $n \equiv N_c$ in the multiple-gene system. The conservation law (S9) then fixes the free pool,

$$N_f(n) = \frac{N_t - N_i - N_e - n}{\mathcal{A}}, \qquad N_i = \frac{k_{tx,c}}{k_{ini}}, \qquad N_e = k_{tx,c}\tau_e, \tag{S20}$$

The cluster size executes a one-dimensional stochastic process with the increasing and decreasing rates following

$$W_+(n) = \frac{4\pi D a(n)}{V}\,N_f(n), \tag{S21}$$

$$W_-(n) = k_{tx,c} \qquad (n \geq 1), \tag{S22}$$

with $W_-(0) = 0$. The cluster radius is related to the cluster size via

$$a(n) = \left(a_0^3 + \frac{3v_0}{4\pi}\,n\right)^{1/3}. \tag{S23}$$

The probability $P(n,t)$ obeys the master equation

$$\frac{\partial P(n,t)}{\partial t} = W_+(n-1)P(n-1,t) + W_-(n+1)P(n+1,t) - \left[W_+(n) + W_-(n)\right]P(n,t). \tag{S24}$$

##### C2. Fokker–Planck approximation

We now consider a large $n$ and treat it as a continuous variable and expand $F(n\pm 1) = F(n) \pm F'(n) + \frac{1}{2}F''(n) + \cdots$ with $F_\pm(n) \equiv W_\pm(n)P(n,t)$. To second order, Eq. (S24) becomes

$$\frac{\partial P(n,t)}{\partial t} = -\frac{\partial}{\partial n}\left[A(n)P(n,t)\right] + \frac{1}{2}\frac{\partial^2}{\partial n^2}\left[B(n)P(n,t)\right], \tag{S25}$$

with drift and diffusion coefficients

$$A(n) = W_+(n) - W_-(n) = \frac{4\pi D a(n)}{V}N_f(n) - k_{tx,c}, \qquad B(n) = W_+(n) + W_-(n). \tag{S26}$$

##### C3. Stationary distribution and the effective potential

The stationary solution of Eq. (S25) is

$$P_s(n) \propto \frac{1}{B(n)} \exp\left[\int^{n} \frac{2A(n')}{B(n')}\, \mathrm{d}n'\right]. \tag{S27}$$

We note that at the fixed points of the dynamics, $A = 0$, which means that $W_+ = W_- = k_{tx,c}$, so that $B \simeq 2k_{tx,c}$ in their neighborhood. Therefore, we approximate $B \simeq 2k_{tx,c}$, since the nucleation time and lifetime are mostly sensitive to the behavior of $\Phi(n)$ near its extrema, as we show below. Thus, we can write $P_s(n)$ as

$$P_s(n) \propto e^{-\Phi(n)}, \tag{S28}$$

with the dimensionless effective potential

$$\boxed{\Phi(n) = -\int_0^n \frac{A(n')}{k_{tx,c}}\, \mathrm{d}n' = -\int_0^n \left[\frac{4\pi D a(n')\big(N_t - N_i - N_e - n'\big)}{V\, \mathcal{A}\, k_{tx,c}} - 1\right] \mathrm{d}n'.} \tag{S29}$$

Equation (S28) has the form of a Boltzmann distribution in which the transcription rate of CMT $k_{tx,c}$ plays the role of an effective temperature: the condensate is a nonequilibrium steady state, and $\Phi$ is not a free energy. Its extrema coincide with the mean-field steady states,

$$\Phi'(n) = 0 \quad \Longleftrightarrow \quad \frac{4\pi D a(n)}{V} N_f(n) = k_{tx,c}, \tag{S30}$$

i.e., with the roots of the influx–outflow balance. When $N_{t,c} < N_t < N_t(a_0)$, there are two positive roots: the smaller one, $N_c^\ddagger$, is the critical nucleus (a maximum of $\Phi$, the barrier top), and the larger one, $N_c^s$, is the stable condensate size (a minimum of $\Phi$). The sign of the curvature

$$\Phi''(n) = -\frac{1}{\mathcal{A} k_{tx,c}} \frac{d}{dn}\left[\frac{4\pi D a(n)}{V}\big(N_t - N_i - N_e - n\big)\right] \tag{S31}$$

distinguishes the two: $\Phi''(N_c^\ddagger) < 0 < \Phi''(N_c^s)$. In the DLT regime ($N_t < N_{t,c}$), $\Phi$ increases monotonically from the boundary minimum at $n = 0$, with

$$\Phi'(0) = 1 - \frac{4\pi D a_0 (N_t - N_i - N_e)}{V\, \mathcal{A}\, k_{tx,c}} > 0, \tag{S32}$$

which is positive precisely when the bare promoter cannot sustain a cluster.

##### C4. Radius representation

Changing variables from $n$ to the cluster radius via $dn = (4\pi a^2/v_0)\, \mathrm{d}a$ gives the equivalent form

$$\Phi(a) = -\frac{4\pi}{v_0} \int_{a_0}^{a} \left[\frac{4\pi D a'\, N_f\big(n(a')\big)}{V\, k_{tx,c}} - 1\right] a'^2\, \mathrm{d}a', \tag{S33}$$

which is the quantity plotted when visualizing the potential landscape as a function of cluster radius. Figure S1 shows $\Phi(a)$ in the single-gene case ($\mathcal{A} = 1$) for $N_t = 130$, 220, and 900, using the parameters in Table S2. These examples illustrate, respectively, a regime with only the DLT state, a bistable regime with both the DLT and CMT states, and a regime with only the CMT state.

##### C5. Nucleation time from the DLT-only state and lifetime of a Pol II condensate

In the bistable regime, the DLT-only state sits at the boundary minimum $n = 0$ of $\Phi$, and condensate formation requires crossing the barrier at $N_c^\ddagger$. Let $T(n)$ be the mean first-passage time (MFPT) to $N_c^\ddagger$ starting from cluster size $n$. $T(n)$ obeys the backward Kolmogorov equation associated with Eq. (S25),

$$A(n)\, T'(n) + \frac{B(n)}{2}\, T''(n) = -1, \tag{S34}$$

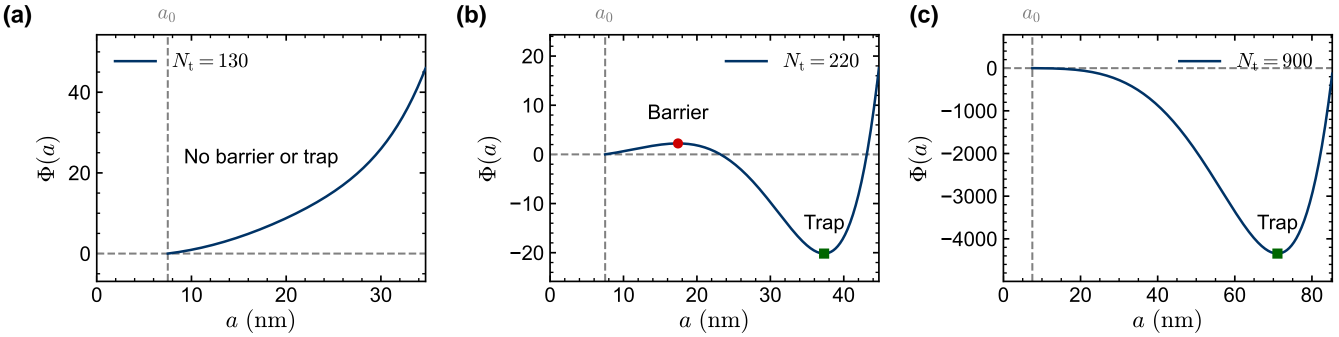


FIG. S1. Effective potential $\Phi(a)$ [Eq. (S33)] in the single-gene case ($\mathcal{A} = 1$), using the same parameters as Fig. 1 of the main text. (a) $N_t = 130 < N_{t,c}$. The potential increases monotonically from the boundary minimum, and no condensate can form. (b) $N_t = 220$. A nucleation barrier at the critical nucleus (circle) separates the boundary minimum from the stable condensate minimum (square). (c) $N_t = 900 > N_t(a_0)$. There is no nucleation barrier in this case.

with a reflecting boundary at the origin and an absorbing boundary at the barrier top,

$$T'(0) = 0, \qquad T\left(N_c^{\ddagger}\right) = 0. \tag{S35}$$

Solving Eq. (S34) with Eq. (S35) and using $B \simeq 2k_{tx,c}$ and $A/k_{tx,c} = -\Phi'$ gives the MFPT from the DLT-only state to the DCM state,

$$\boxed{\tau_{nuc} = T(0) = \int_0^{N_c^{\ddagger}} \frac{\mathrm{d}y}{k_{tx,c}} \, e^{\Phi(y)} \int_0^y \mathrm{d}z \, e^{-\Phi(z)}.} \tag{S36}$$

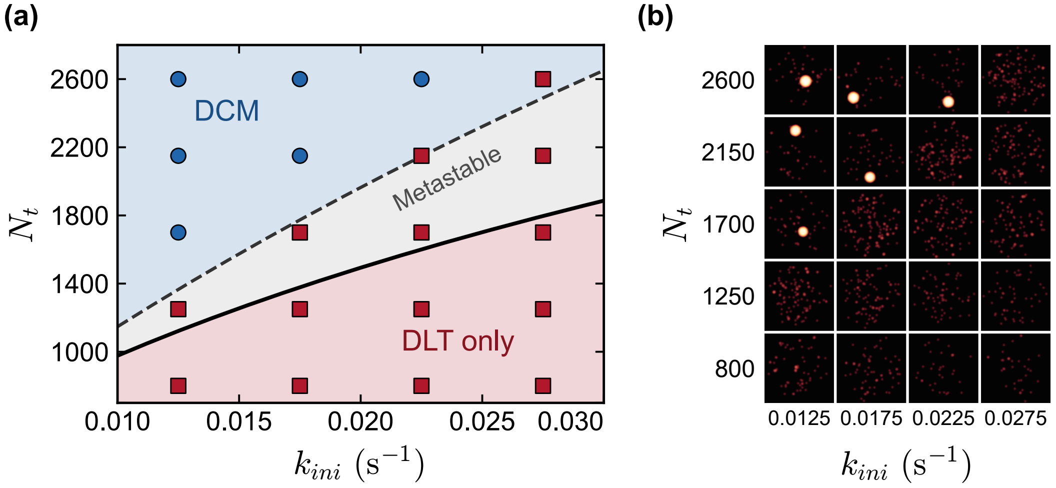


FIG. S2. (a) Phase diagram of transcription states. For $N_t$ below the solid curve, the DLT-only state is the only possible state. The dashed curve represents the parameters at which the mean time to the first nucleation event is $\tau_{first} = \tau_{nuc}/400 = 2 \times 10^8$ s. In this figure, a red square indicates that no stable condensate occurs during the last $10^4$ s, while a blue circle indicates the opposite (see the detailed criteria in Sec. D). Note that the total duration of the simulations is $2 \times 10^8$ s. Consistent with our theory, the DCM state does not occur in the gray region within the simulation window, although it exists in principle. The parameters for this figure are the same as in Figs. 1 and 2 in the main text except $D = 2 \times 10^{-4}\ \mu\mathrm{m}^2/\mathrm{s}$, $k_{load} = 0.1\ \mathrm{s}^{-1}$, $\tau_e = 90$ s. (b) Simulated Pol II images of the sample points in (a).

Here, we assume that the barrier crossing limits the MFPT from the DLT-only state to the DCM state, and once $n$ crosses the barrier, the following relaxation should be instantaneous. We also argue that nucleation at the $n_g$ promoters should be independent, as their individual impact on the number of free Pol II molecules is negligible.

Therefore, the mean time to the first event is

$$\tau_{\text{first}} \simeq \frac{\tau_{nuc}}{n_g}. \tag{S37}$$

We evaluate Eq. (S36) numerically and find very good agreement between simulations and the predictions (Figure S2). When the barrier $\Delta\Phi^{\ddagger} \equiv \Phi(N_c^{\ddagger}) - \Phi(0) \gg 1$, Eq. (S36) is dominated by the barrier top in the outer integral and by the boundary minimum in the inner one, giving

$$\tau_{nuc} \simeq \frac{1}{k_{tx,c}\,\Phi'(0)} \sqrt{\frac{\pi}{2\,|\Phi''(N_c^{\ddagger})|}}\; e^{\Delta\Phi^{\ddagger}}. \tag{S38}$$

We next estimate the lifetime of a stable Pol II condensate using the Kramers formula [1]:

$$\tau_{life} \simeq \frac{2\pi}{k_{tx,c}\sqrt{\Phi''(N_c^s)|\Phi''(N_c^{\ddagger})|}} e^{\Delta\Phi_{\text{diss}}}, \qquad \Delta\Phi_{\text{diss}} = \Phi(N_c^{\ddagger}) - \Phi(N_c^s). \tag{S39}$$

Here $N_c^s$ is the stable minimum and $N_c^{\ddagger}$ is the barrier top. We note that in this work, once stable Pol II condensates form in the stochastic simulations, they virtually never dissolve, presumably due to their large size.

#### Section D. STOCHASTIC SIMULATIONS OF THE MULTI-GENE MODEL

In our stochastic simulations, all Pol II molecules are initially diffusing. We simulated the events using the rates in Table S1 with the Gillespie algorithm [2].

TABLE S1. Stochastic events at gene $i$. Each event transfers one Pol II molecule from the initial state to the final state.

| Event | Transfer | Rate |
| --- | --- | --- |
| Capture | $N_f \to N_{c,i}$ | $4\pi D a_i N_f / V$ |
| Loading | $N_{c,i} \to N_{i,i}$ | $k_{load}$ if $N_{c,i} > 0$ and $N_{i,i} = 0$ |
| Initiation | $N_{i,i} \to N_{e,i}$ | $k_{ini} N_{i,i}$ |
| Termination | $N_{e,i} \to N_f$ | $N_{e,i}/\tau_e$ |

*Phase diagram.* For Fig. 2(a) in the main text, we simulated five independent trajectories of $2 \times 10^8$ s for each sampled parameter. A parameter point is classified as DCM if, in at least three runs, one gene's corresponding $N_{c,i}$ stays at or above 10 throughout the final $10^4$ s. Otherwise, the parameter point is classified as DLT-only. The same protocol is applied to Fig. S2.

*Gene classification.* For both the $N_t = 130$ and $N_t = 900$ examples of Fig. 2 in the main text, we selected the final $10^4$ s observation window after the system reached steady state. We classified a gene as CMT if its mean cluster size over this window exceeded 10 Pol II molecules, and as DLT otherwise. The simulated images (Fig. 2d,f) show $Q_i \equiv N_{c,i} + N_{i,i}$ particles at each gene in a single snapshot, with arbitrary gene positions and a common intensity scale.

*Distributions.* All distributions in Fig. 2(g-n) in the main text use the final $10^4$ s. We sampled cluster sizes $Q_i \geq 3$ every 10 s. Observed lifetimes are the portions of continuous $Q_i \geq 3$ episodes within this window, pooled over 100 runs per condition. Episodes spanning the window are reported as $\geq 10^4$ s. DLT histograms are normalized within the DLT population.

The transcription rate is computed as the initiation count divided by the window duration. We counted a gene as active at time $t$ if it initiated in $(t - \tau_e, t]$. For $m(t)$ active genes, $P_a = \langle m(t) \rangle_t / n_g$, where $\langle m(t) \rangle$ is the time averaged active gene number.

TABLE S2. Parameters used in Figs. S1, S2 and main text Figs. 1, 2.

| Symbol | Meaning | Value |
|---|---|---|
| $D$ | Pol II diffusion coefficient | $10^{-3}\ \mu\mathrm{m}^2/\mathrm{s}$ |
| $R$ | Domain radius ($V = 4\pi R^3/3$) | $1.24\ \mu\mathrm{m}$ |
| $a_0$ | Promoter radius | 7.5 nm |
| $v_0$ | Volume per Pol II in a cluster | $1.77 \times 10^{-24}\ \mathrm{m}^3$ |
| $k_{ini}$ | Initiation rate | $1/175\ \mathrm{s}^{-1}$ |
| $k_{load}$ | Loading rate | $1\ \mathrm{s}^{-1}$ |
| $\tau_e$ | Elongation time | 40 s |
| $n_g$ | Number of genes (multiple-gene model) | 400 |

#### Section E. MOLECULAR DYNAMICS SIMULATIONS

##### E1. Details of MD simulations

We simulate Pol II molecules and chromatin modeled as a bead–spring chain using overdamped Brownian dynamics in OpenMM, where the dynamics of particle $i$ follows

$$\frac{dr_{i\alpha}}{dt} = \frac{F_{i\alpha}}{\eta_i} + \sqrt{\frac{2k_BT}{\eta_i}}\xi_{\mathbf{i}\alpha}. \tag{S40}$$

Here, $\alpha$ represents the coordinate direction in 3D and $F_{i\alpha}$ is the force that depends on the interaction potential, which we explain later. $\eta_i$ is the friction coefficient, related to the diffusion constant via $D_i = k_BT/\eta_i$, where $k_B$ is the Boltzmann constant and $T$ is the temperature. $\xi_{i\alpha}$ is a white noise whose autocorrelation function follows $\langle \xi_{i\alpha}(t_1)\xi_{j\beta}(t_2)\rangle = \delta_{ij}\delta_{\alpha\beta}\delta(t_1 - t_2)$. We nondimensionalize the model by setting the length, energy, and time units as

$$\sigma = 15\ \mathrm{nm}, \qquad \varepsilon = k_BT, \qquad \tau_0 = \sigma^2/D = 0.225\ \mathrm{s}, \tag{S41}$$

where $\sigma$ is the Pol II diameter and $D = 10^{-3}\ \mu\mathrm{m}^2/\mathrm{s}$ is the diffusion constant for free Pol II. In our simulation, each chromatin bead has a diameter of 10 nm and represents about 200 bp. Genes occupy non-overlapping segments of 100 beads, with one end chosen at random as the promoter. For the chromatin beads, we set their diffusion constant to $2 \times 10^{-3}\ \mu\mathrm{m}^2/\mathrm{s}$. The interaction potentials are in Table S3.

We first relaxed the system without the transcription-tether interaction for $2 \times 10^3\tau_0$. We then simulated the full model for $1.6 \times 10^5\tau_0$ with a step of $2 \times 10^{-4}\tau_0$. The system size and simulation details are included in Table S4. The cubic box has soft, non-periodic walls. In Table S3, $\delta_\alpha$ is the distance outside the box along axis $\alpha$ (zero inside).

TABLE S3. Interaction potentials. Here, $\sigma_{ij} = (\sigma_i + \sigma_j)/2$ for particles of diameters $\sigma_i$ and $\sigma_j$. For Pol II pairs, $m = 1$ if neither particle is elongating and $m = 0$ otherwise. For potentials with an upper cutoff in $r$, there is no interacting force beyond the cutoff.

| Interaction | Potential | Parameters or range |
|---|---|---|
| Chromatin backbone | $\frac{1}{2}K_b(r - r_b)^2$ | $K_b = 20$, $r_b = 2/3$ |
| Nonadjacent chromatin beads | $\frac{1}{2}K_r(r - \sigma_{ij})^2$ | $K_r = 100$, $r < \sigma_{ij}$ |
| Chromatin–Pol II | $4[(\sigma_{ij}/r)^{12} - (\sigma_{ij}/r)^6] + 1$ | $\sigma_{ij} = 5/6$, $r < 1$ |
| Pol II–Pol II | $4\varepsilon_p[r^{-12} - mr^{-6}]$ | $\varepsilon_p = 3.5$, $r < 4$ |
| Transcription tether | $\frac{1}{2}K_t(r - r_t)^2$ | $K_t = 30$, $r_t = 5/6$ |
| Box walls | $K_w \sum_\alpha \delta_\alpha^2$ | $K_w = 100$ |

Every 1000 steps (0.045 s), we let an empty promoter check whether a free Pol II is within $2\sigma$; if so, we let it bind via the transcription tether interaction (Table S3). Eligible pairs are processed in random order, with at most one binding per promoter and per Pol II molecule. This means that $k_{load}^{\mathrm{MD}} = (0.045\ \mathrm{s})^{-1}$ to compare with theory. Bound Pol II remains tethered to the promoter for an exponentially distributed waiting time of mean $1/k_{ini} = 175$ s, checked on the same update grid. On escape, it loses Pol II–Pol II attraction and its tether advances one bead every $1.8\tau_0$, giving a fixed elongation time

$$\tau_e^{\mathrm{MD}} = 99(1.8\tau_0) = 178.2\tau_0 \simeq 40 \text{ s}. \tag{S42}$$

Termination releases the tether and restores Pol II–Pol II attraction.

TABLE S4. System sizes and simulation details.

| System | Chromatin beads | Genes | Pol II ($N_t$) | Box side |
|---|---|---|---|---|
| Single gene (main text Fig. 3, Fig. S3) | 500 | 1 | 10, 30 | 300 nm |
| Multiple genes (main text Fig. 4) | 5000 | 10 | $20, \ldots, 80$ | 600 nm |

#### E2. Single-gene analysis

For the population classification in the main text (Fig. 3), we compute $N_i$ and $N_e$ as the number of Pol II molecules in the initiating and elongation states. We consider a Pol II cluster promoter-associated if at least one particle of this cluster lies within $2\sigma$ of the promoter. Pol II molecules in promoter-associated clusters are included in $N_c$, and the rest are included in $N_f$. For main text Fig. 3(b), we compare the means with the stable condensate solution of main text Eq. (2).

At $N_t = 10$, Eq. (2) of the main text admits a steady-state condensate. In the MD simulation, however, the promoter was in contact with a cluster of at least three Pol II molecules for only 15.5% of the trajectory (Fig. S3). We argue that at this low copy number, clusters dissolve due to 3D spatial effects and/or finite time-step effects.

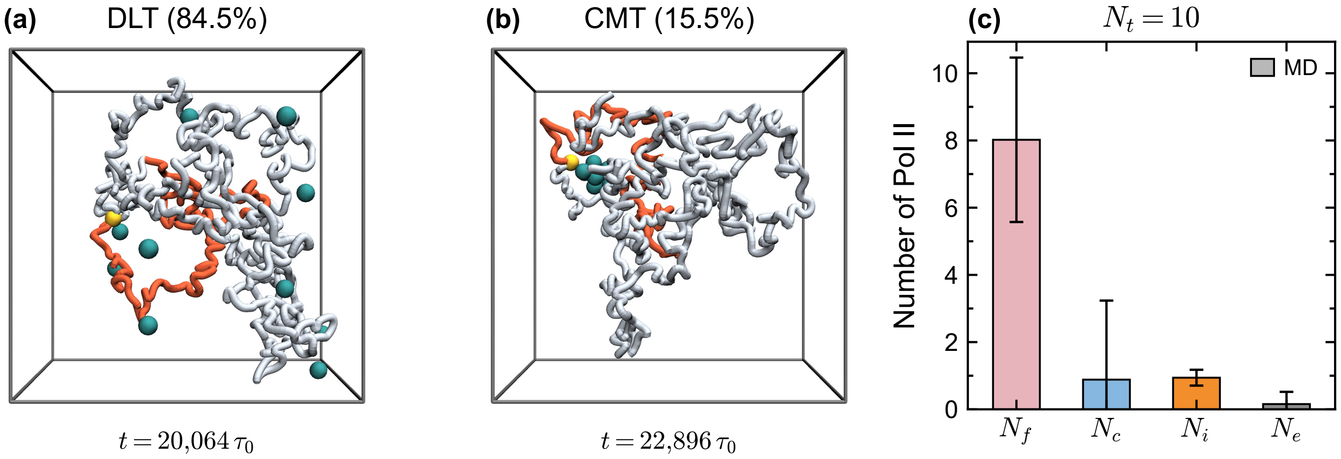



FIG. S3. Single-gene MD simulation at $N_t = 10$. (a,b) Representative snapshots of DLT and CMT, respectively. Percentages give the fraction of the full $1.6 \times 10^5\,\tau_0$ trajectory spent in each state. (c) Mean populations of the four Pol II states. Error bars show temporal standard deviations.

#### E3. Multiple-gene analysis

We analyzed three independent runs for each $N_t = 20, \ldots, 80$. A promoter is in contact with a stable condensate when it lies within $2\sigma$ of any member of a connected group of at least three Pol II molecules.

For the main text Fig. 4(e), we sampled 20 windows of duration $W = 2 \times 10^4 \tau_0$ uniformly per independent run, allowing overlap. For each gene, the fraction $f$ of the window spent in contact with a stable condensate defines DLT ($f \leq 0.1$) or CMT ($f \geq 0.9$). At $N_t = 20$, we retained all DLT observations to compute the transcription rates. At $N_t = 80$, we used only windows containing both classes to compute the transcription rates for DLT and CMT genes, respectively. The rate is the number of promoter captures divided by $W$, normalized by $k_{tx,c}$. We averaged rates first over genes of each class within a window, then equally over windows within a run (large symbols in main text Fig. 4(e)). Small symbols in main text Fig. 4(e) denote the transcription rate of every DLT and CMT gene across all windows. We compared the three run means by Welch's $t$ test for DLT across $N_t$ and by a paired $t$ test for DLT versus CMT within the same $N_t = 80$ runs. Both tests were two-sided.

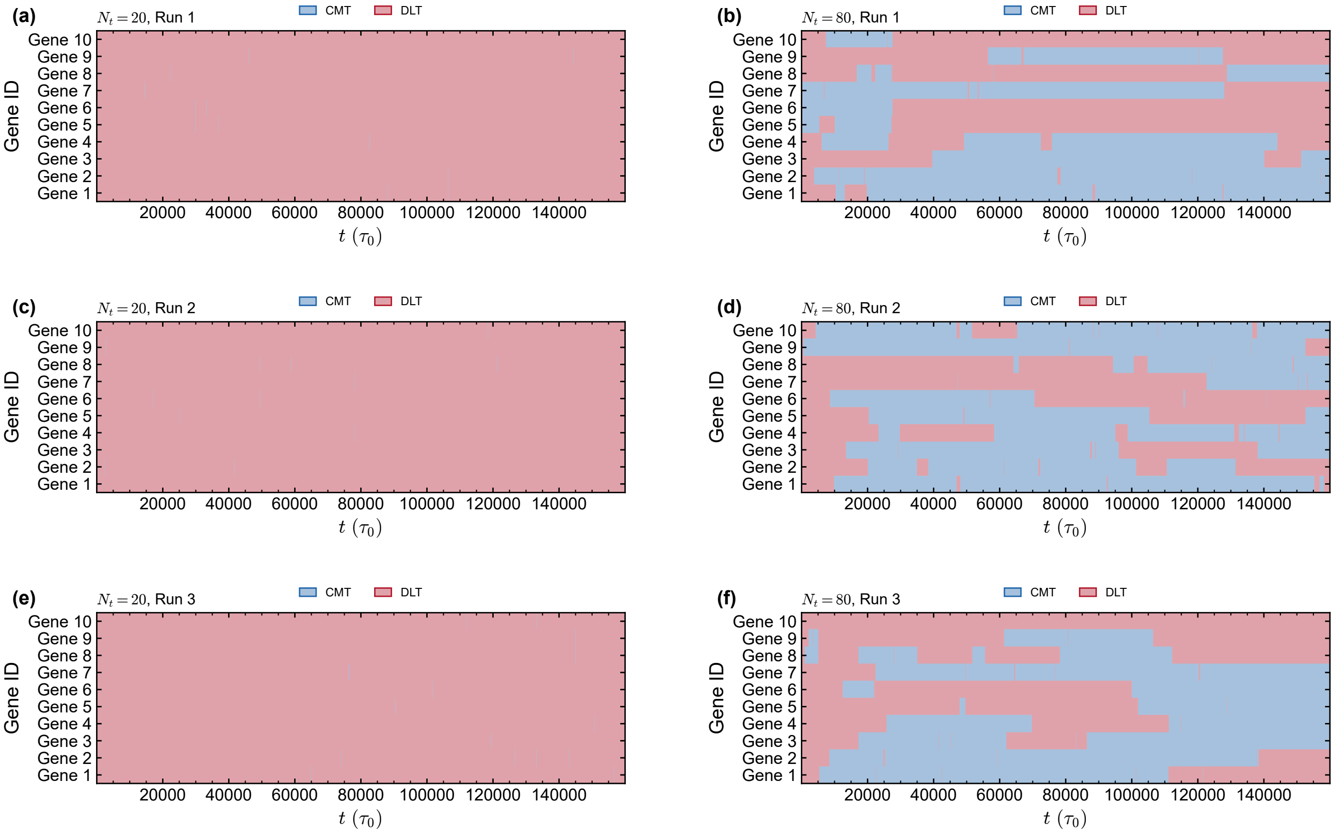


FIG. S4. Time evolution of the transcription state of each gene in three independent runs (rows). Panels (a), (c), and (e) show $N_t = 20$, and panels (b), (d), and (f) show $N_t = 80$. Blue denotes CMT and red denotes DLT.

For visualization in main text Fig. 4(h–j), we assigned each chromatin bead to the nearest promoter along the chain, yielding ten non-overlapping segments separated by the sequence midpoints between neighboring promoters. Each segment has a distinct color. We computed its convex hull from bead centers within $r_c = 200$ nm of the condensate center. The corresponding chain views are shown in Fig. S5.

---


[1] H. A. Kramers. Brownian motion in a field of force and the diffusion model of chemical reactions. *Physica*, 7(4):284–304, 1940.

[2] Daniel T Gillespie. A general method for numerically simulating the stochastic time evolution of coupled chemical reactions. *Journal of computational physics*, 22(4):403–434, 1976.

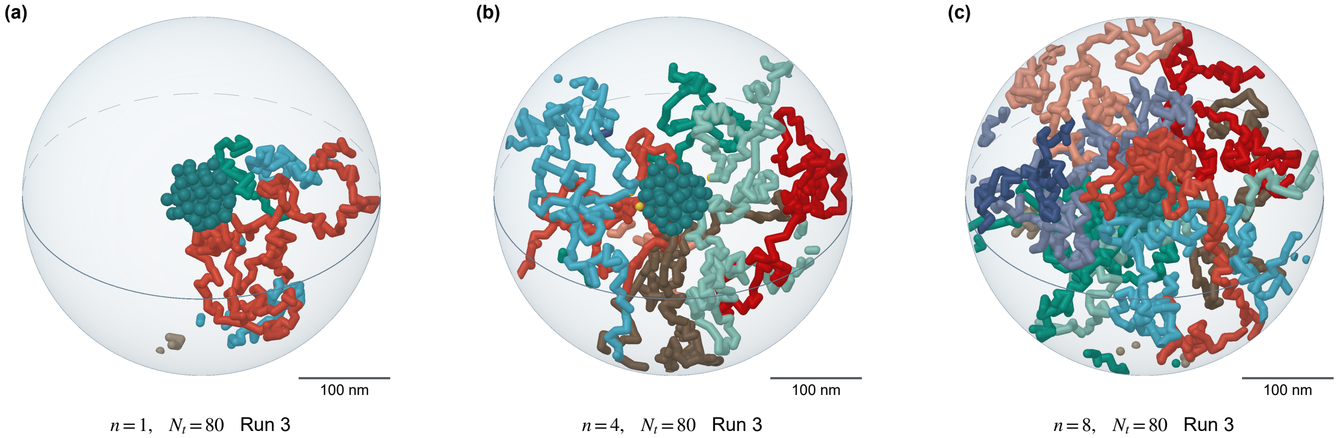



FIG. S5. Chain representations of the configurations in main text Fig. 4(h–j), retaining the same viewing angles and colors. Panels (a–c) show one, four, and eight condensate-bound promoters, respectively ($N_t = 80$, Run 3). Only beads within $r_c = 200$ nm are displayed, with chains drawn as tubes of radius 5 nm.
